# Accelerated absorption of human insulin (Humulin R) administered via a vascularizing permeable microchamber implanted subcutaneously in sheep and minipigs

**DOI:** 10.64898/2026.12.03.770882

**Authors:** Amy C. Kelly, Leah V. Steyn, Trisha M. Fabijanic, Robert Johnson, Delaney A. Drew, Demetri A. Vlahos, Stephanie Rinaldi, Scott Ajax, Elisa H. Johnson, Thomas Loudovaris, Sean W. Limesand, Chiu-Hsieh Hsu, Charles W. Putnam, Klearchos K. Papas

**Affiliations:** Department of Surgery, University of Arizona, Tucson, AZ USA; Procyon Technologies LLC; Animal and Comparative Biomedical Sciences, University of Arizona, Tucson, AZ USA; Mel & Enid Zuckerman College of Public Health, University of Arizona, Tucson AZ USA

**Keywords:** Human insulin, minipig, sheep, diabetic, subcutaneous absorption, implanted microchamber, plasma insulin concentration, blood glucose, histology, foreign body reaction, streptozotocin (STZ), neovascularization

## Abstract

To counter the slow, inconsistent absorption of subcutaneously (SC) injected or infused insulin, we have developed implantable, vascularizing microchambers for SC insulin delivery. Previously we reported that in diabetic rats, regular insulin delivered via an implantable, vascularizing microchamber was more rapidly absorbed than needle injection. Here, we present observations in two larger animal models, nondiabetic sheep and STZ-diabetic minipigs. In sheep, the time to peak concentration of 10 units Humulin R delivered by SC injection was 50 min whereas an identical dose infused via a SC, 0.5 cm^2^ planar footprint area microchamber implanted 30-60 days earlier was 15 min. In minipigs, the cognate measurements were SC: 180 min and by microchambers implanted 28-49 days earlier, 15 min. In the STZ-diabetic minipig, the metabolic clearance rate of glucose was correspondingly improved: over the first 15 min, the slope of the glucose curve was -2.3 mg/dL/min after SC injection and by microchamber, -5.6 mg/dL/min, about 2.5 X faster. H&E, anti-CD31, and Masson’s trichrome-stained sections of microchambers retrieved from both species were notable for the absence of foreign body response; instead, an extensive vascular network developed at the host tissue-microchamber interface. We suggest that small SC implantable vascularizing microchambers, by affording more rapid absorption and earlier clearance of insulin, offer an attractive clinical solution for closing the loop of insulin delivery by precision pumps.

## INTRODUCTION

Whether insulin is delivered by syringe, pen or precision pump, the physiological delivery of the intended dosage is unpredictably distorted by the delayed, variable absorption into the bloodstream of subcutaneous (SC) insulin ^1,2^. The performance of even the most sophisticated closed-loop systems or “artificial pancreases” ultimately depends upon rapid, consistent uptake of insulin delivered into the SC space ^3–6^.

A weak link between a precision pump and the patient’s blood stream is the cannula inserted into the SC tissue; it is prone to complications and failures compromising insulin delivery ^7,8^ and can evoke a foreign body response (FBR) composed of an inflammatory cell infiltration around the implant accompanied by the deposition of collagen and layers of fibroblasts. However, insulin delivered by even a perfectly functioning cannula may be erratically absorbed; time to peak insulin after bolus pump delivery is reported to vary between 89 and 125 min ^9^. Although rapid and ultra-rapid-acting insulin formulations have reduced the interval to peak insulin concentration ^3^ to some extent, *e.g.,*39 min ^10^, they too are subject to intra- and inter-patient variability which confounds patients’ attempts to achieve the desired glucose regulation ^2^, especially periprandial and post-exercise control. Many factors contribute to slow, variable absorption from the SC tissue ^11^: its vascularity is variable and is further altered by repeated needle or pen injections, or placements of pump cannulae ^7,8,12^. Morphologic differences in the SC tissues contribute to variability in the response to a given dose; unanticipated variability is well documented ^1,13–15^ and renders consistent dosing difficult ^16,17^.

Seeking to both accelerate and improve the accuracy of uptake of insulin from the SC space, we have developed small planar polytetrafluoroethylene (PTFE) microchambers for implantation. Previously, we reported a study in rats wherein regular insulin (Humulin R), delivered via a 1.5 cm² footprint area microchamber, exhibited significantly superior pharmacokinetics in comparison to conventional needle and syringe injection; inter-subject variability was also reduced ^18^. Histologic examination of the surrounding tissues revealed a well-developed neovasculature (without FBR) within a month of implantation ^18^.

We have previously shown that the normal ^19^ as well as the nude rat ^18,20^ is capable of developing a FBR to implanted materials/membranes that lack an open pore outer surface ^21^. However, a microchamber possessing an outer surface with a 5 to 10 micron pore architecture has been shown to be highly suitable for insulin delivery with improved absorption rates ^18^. An important next step toward application in diabetic patients is preclinical evaluation in larger animal models which more closely reflect the body weight, anatomy and physiology of diabetic persons ^22,23^.

We now report accelerated insulin uptake in non-diabetic sheep and in the diabetic minipig. In addition, we show concomitant superior glucose regulation when regular insulin is delivered via SC implanted, vascularized microchambers ^22–25^ in the diabetic minipig. The more rapid absorption of insulin also leads to its more rapid clearance, thereby reducing the probability of post administration hypoglycemia.

## MATERIALS AND METHODS

### Sheep

Columbia-Rambouillet crossbred sheep (n=16) were 1–3 years old and ranged from 45-60 kg. The experiments were conducted under IACUC Protocol #2022-0873, approved May 29, 2025, at the University of Arizona Agricultural Research Center. Sheep implanted with microchambers were all male (n=9); they were also included in syringe and needle SC injection control studies. An additional 7 female sheep of similar age and weight were used for SC injection studies only.

### Miniature pigs

All procedures were performed in accordance with guidelines established by the Institutional Animal Care and Use Committee (IACUC) of the University of Arizona, which approved the experimental protocols used in this study (approval no. 15-565). Female Yucatan minipigs ^24^ were obtained from Premier Biosource (www.premierbiosource.com). The pigs were 9.5 ± 1 weeks old upon arrival and weighed 9.6±1 kg; their weights varied from 12-19 kg during subsequent tests. Their weights were monitored to assist in management of their diabetes; weight gain averaged 0.5±0.04 kg/week, which is similar to that of age-matched healthy minipigs.

### Induction of diabetes in minipigs with streptozotocin (STZ)

Minipigs were rendered diabetic by an intravenous injection of streptozotocin (STZ, 150 mg/kg in 60 uL of 0.1M sodium citrate buffer (pH 4.5) over 10-15 min). The threshold for successful induction of diabetes was a blood glucose concentration >200 mg/dL within three days of STZ dosing.

Blood glucose concentrations were measured with a commercial glucometer (Freestyle Lite, Abbot) at least once daily for the duration of the study; the target range was 150-350 mg/dL. Hyperglycemic pigs were treated with short acting (Humulin R) and/or long acting (Lantus) insulin. Hypoglycemia (blood glucose concentration ≤ 35mg/dL) was reversed with 50% dextrose, given orally or intravenously.

Because sheep are ruminants and thus do not respond to either endogenous or exogenous insulin in corresponding fashion to minipigs and humans ^26^, they were not rendered diabetic; instead, the endpoint in sheep insulin absorption tests was the timing of peak plasma insulin concentrations after administration.

### Fabrication of insulin delivery microchambers

The 0.5 cm^2^ footprint surface area planar microchambers (Procyon Technologies LLC) were fabricated from two bilayer PTFE membranes welded together to create an infusion chamber with a nominal internal volume of ∼8 μL (**Figure 1)**. The outer layer of electrospun PTFE (20 μm thick, pore size 5 μm) serves to induce neovascularization; the inner membrane (40 μm thick, pore size 0.45 μm) allows the bidirectional passage of interstitial fluid and the outward flow of insulin while preventing entry of host cells into the infusion chamber.

**Figure 1.**
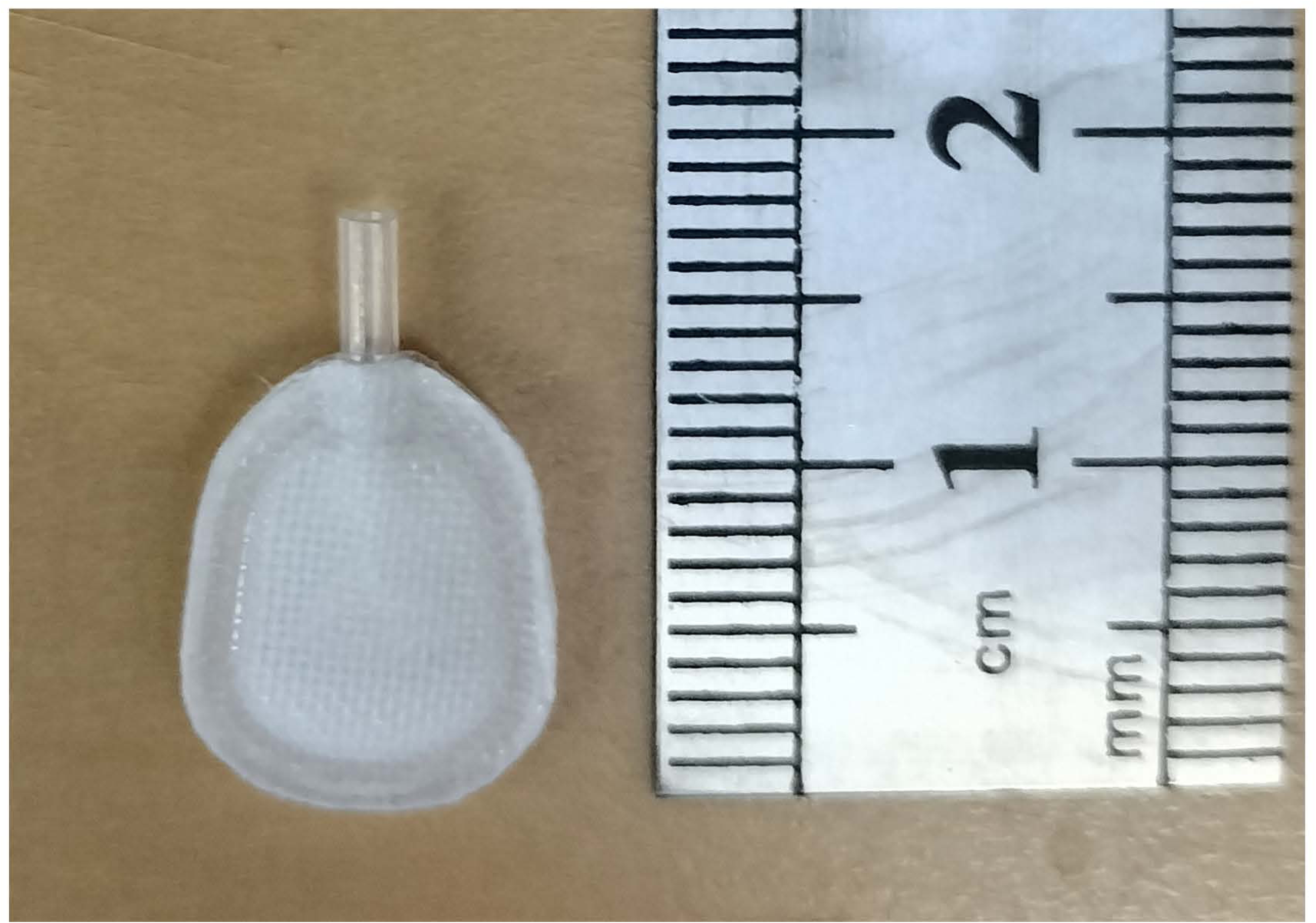
The 0.5 cm^2^ planar footprint surface area Procyon microchamber.

### Implantation of insulin delivery microchambers

Microchambers were implanted in the SC tissues of the neck of each minipig or the back and/or rump of sheep. Through a midline incision, pockets were created on either side by blunt dissection, a single microchamber was placed into each pocket, and its injection catheter was tunneled beneath the skin then exited through a stab wound; the incision was closed with suture. To protect injectable implants in minipigs, their wounds were covered with Tegaderm dressings (3M) and medical wrappings. Skin traversing components in sheep were observed for 2-7 days post operatively to ensure wound healing; sheep were dressed in fabric jacket covers.

### Insulin absorption (IAT) or insulin absorption/glucodynamic testing (IAGT)

IATs or IAGTs were performed 28 to 49 days post-implantation, under light sedation in diabetic pigs, which were neither fasted nor did they receive exogenous insulin for 24 hours before the test. A dose of 5 units (Humulin R, Eli Lilly, Inc.) was administered at time = 0. In control studies, undiluted insulin was given by standard SC injection; for infusion by microchamber, insulin was diluted in 0.5 mL sterile saline, then infused over 3-5 min.

Blood samples were collected before administration of insulin and at 5, 15, 30, 45, 60, 90, 120, 180, 240, and 360 minutes. After 120 minutes, pigs were relieved of sedation and given access to food; glucose data were not considered thereafter. At each timepoint, blood for plasma insulin analysis was collected in EDTA tubes, centrifuged, and the plasma frozen for later analysis.

Insulin absorption tests were performed in sheep implanted with microchambers 30-60 days previously. The routes of administration of 10 units Humulin R were: *subcutaneous injection* (SC, n=13) delivered by 1 mL syringe into the left shoulder or side, and 0.5 cm^2^ *microchamber infusion* (n=8) delivered manually by a connected syringe or insulin pump (Tandem t:slim X2 Insulin Pump); and *intravenous infusion* (IV, n=6) via an indwelling jugular catheter, followed by a 1mL saline flush and a heparin flush (0.5 mL of 50U/mL heparin in 0.9% saline). The sampling times were 2,5,10,15,20,25,30,40,50,60,90,120. However, because of difficulties securing the first two samples, the IV time course ran from 10 to 120 min.

Blood sampling in sheep was performed without sedation using an accessible jugular catheter placed before initiating the IAT study and maintained for up to 2 weeks by daily heparinized saline flushes; the indwelling venous catheter allowed frequent blood sampling without anesthesia. For all IAT studies, blood samples were collected 15 and 5 minutes before insulin administration. T=0 was assigned as the moment when the insulin dose had been completely delivered; the subsequent time points were 5, 10, 15, 20, 25, 30, 40, 50, 60, 90, 120, 150, 180, 240, 300, and 360 minutes. Plasma glucose and lactate concentrations were measured periodically during and after the test to monitor animal health.

### Glucose and insulin assays

In minipigs, freshly drawn blood was analyzed for glucose using the Abbott Freestyle Lite 2 glucometer. For sheep, plasma glucose and lactate were measured in plasma following centrifugation (16,000×g for 2 min at 4°C), using a YSI model 2900 SELECT Biochemistry Analyzer.

Human insulin (*i.e.,* Humulin R) in plasma samples was assayed with the Alpco (human) Insulin ELISA kit (Alpco, 80-INSHU-E01.1), according to the manufacturer’s protocol. Because of the considerable cross-reactivity of porcine insulin with human insulin in this ELISA, the diabetic status of each pig was confirmed before the IAGT using the Mercodia Porcine Insulin kit (10-1200-01); its detection limit is reported as ≤1.15 mU/L (6.90 pmol/L).

Sheep plasma samples were also assayed with the Alpco Human Insulin ELISA kit. In baseline plasma samples collected from non-diabetic, non-insulin-treated sheep, a variable endogenous sheep insulin signal was detectable by the human ELISA assay. This baseline value was negligible relative to plasma insulin levels appearing after administration of 10 units of Humulin R by either SC injection or microchamber delivery.

For both species, human insulin ELISAs were performed in duplicate; the intra-assay coefficient of variation (CV) was calculated for each duplicate pair and was always ≤ 13%.

### Histology of explanted microchambers

Minipigs were euthanized on days 57 to 66 and sheep on days 30 - 60 post implantation, according to IACUC protocols. Each microchamber with its surrounding SC tissue was explanted. After formalin fixation, the microchamber and tissue were embedded in paraffin by a standardized protocol that assured consistent orientation of the microchamber. FFPE sections were stained with hematoxylin and eosin (H&E), Masson’s trichrome stain (Sigma-Aldrich, HT15-1KT, according to the manufacturer’s protocol), or by immunohistochemistry (IHC) for CD31, a marker of endothelial cells of the vascular and lymphatic systems ^27^, which has proven both accurate and useful in revealing and quantifying microvascular density in fat and other tissues, including malignancies ^28–31^. In each animal, at least one microchamber was reserved for histologic study and was not submitted to insulin infusions.

### Statistical analysis

AUC of insulin concentrations or normalized insulin values over time was calculated using natural spline interpolation. Due to the relatively small sample size, Tmax and AUC were summarized using median (IQR-Interquartile Range) by group. The Wilcoxon rank-sum test was then performed to compare outcomes between groups. Because in some IAGTs, glucose values were not available at some time points, a linear mixed effects model with a random intercept accounting for within-animal correlation was fitted to estimate the decrement per min in glucose level between 0 and 120 minutes and to compare the decrement between groups.

Statistical analyses were conducted with Graph Pad Prism (11.0.1). Unless otherwise indicated, graphs display the mean and SEM or SD, as appropriate. The relevant statistical tests and significances are described in the figure legends.

## RESULTS

### In nondiabetic sheep the absorption of regular insulin is accelerated when delivered via a SC-implanted, vascularized 0.5 cm^2^ footprint microchamber

In comparison to the minipig and other larger animals, the sheep model has several advantages: they closely approximate humans in body weight; ruminate metabolism tolerates clinically relevant doses of human insulin; and they are docile hence easily trained to and tolerant of instrument vests during chronic experiments. Potential disadvantages of the sheep model include: ovine insulin cross-reacts with human insulin in most ELISA assays; the peculiar features in adult sheep of glucose and insulin metabolism invalidate glucose as a marker of exogenous insulin effect; and finally, little is known of the elimination of exogenous (human) insulin in adult sheep.

To determine the degree to which cross-reactivity of ovine and human insulin in the ELISA assay (see **Materials and Methods**) perturbs the read-outs of human insulin in blood samples, insulin concentrations pre- and post-normalization by min max rescaling were compared. Min max rescaling mitigates the contribution of endogenous insulin while preserving the effect on concentration of exogenously administered insulin. The test data set was a compilation of 13 SC insulin tolerance tests. As expected, the normalized data points mirrored the raw data: the peak time was unchanged, and the decrement of the normalized curve was modest (**Figure 2A**). We concluded that the contribution of endogenous ovine insulin to total plasma insulin concentration was minimal in comparison to the effect of the exogenous dose, and that min max rescaling effectively further minimizes distortion of plasma human insulin concentrations by endogenous ovine insulin.

**Figure 2.**
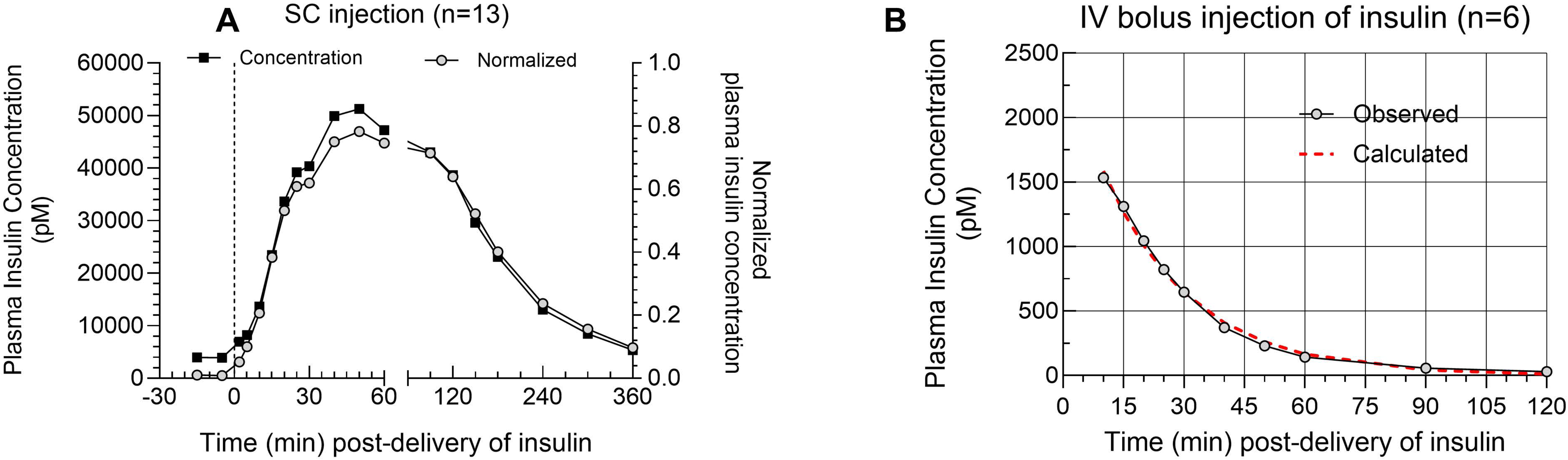
**A.** Data from the human insulin ELISA assay of plasma samples obtained after SC injection of Humulin R in sheep were compared before and after normalization by the min max rescaling method. The *median* peak times (50 min) were identical and the contribution of endogenous insulin to total plasma insulin concentration was minimal. **B.** Plasma insulin concentrations after *intravenous* insulin elimination tests in sheep. Overlaid on the experimental data is the fitted curve (see text).

The second concern, that in sheep, blood glucose is not a valid marker of the metabolic effect of exogenous human insulin is inherent in the model; therefore, blood glucose samples were only obtained to monitor subject well-being.

Knowledge of drug elimination is of value in interpreting pharmacokinetics after administration into SC tissues (*e.g.,* by injection or by device); because for sheep this data is not readily available, an intravenous (IV) insulin elimination test was performed (see **Materials and Methods**). Insulin concentrations displayed a first order decay curve with a half-life of 15.8 minutes (**Figure 2B**). The data points from 10 to 120 minutes were fitted to a first order exponential decay equation, Ct=Co ∗e^(-Ke*t)^, where Ct is the plasma concentration at any time t, Co is the extrapolated concentration at t=0, Ke is the elimination rate constant and t is time post bolus injection. The curve fitting revealed a Ke=-0.044/min and Co=2364.4 pM insulin. In **Figure 2B**, the observed data are plotted with the calculated values superimposed.The elimination rate constant, Ke=-0.044/min, determined by data from the IV bolus injection, is however much faster than the elimination of insulin delivered to SC sites. The terminal elimination rates, Ke, for device delivery and SC injection were calculated to be -0.0128/min and -0.0086/min respectively. These rates correspond to half-lives of 54.2 min for device delivery and 80.6 min for SC injection. The much slower elimination rates for SC delivery of insulin compared to an IV bolus reflect the slow absorption rate from a SC site: the absorption rate thus controls the elimination rate. This behavior is often referred to as ‘flip-flop kinetics’ ^32,33^. Device delivery accelerates absorption resulting in earlier peak insulin and shorter duration of action.

Delivery of 10 units Humulin R via the 0.5 cm2 microchamber, either as a syringe “push” over ∼3 min into the microchamber or as a pump pulse (∼3.5 min), were compared. There was no significant difference between the two modes of microchamber delivery allowing the data to be combined for comparison with conventional SC injection. Time zero for the IAT, whatever the route, was assigned as the moment that insulin administration had been completed. The insulin absorption data of the two groups - delivery by microchamber and conventional SC injection - were compared by time to peak concentration.

The normalized insulin responses are shown in **Figure 3**. From the plotted curve (**A**), a peak of the SC injected insulin is visually evident at 50 min whereas insulin delivered by microchamber peaks at 15 min. By the Wilcoxon signed rank test, the two groups differ significantly (p<0.0001).

**Figure 3.**
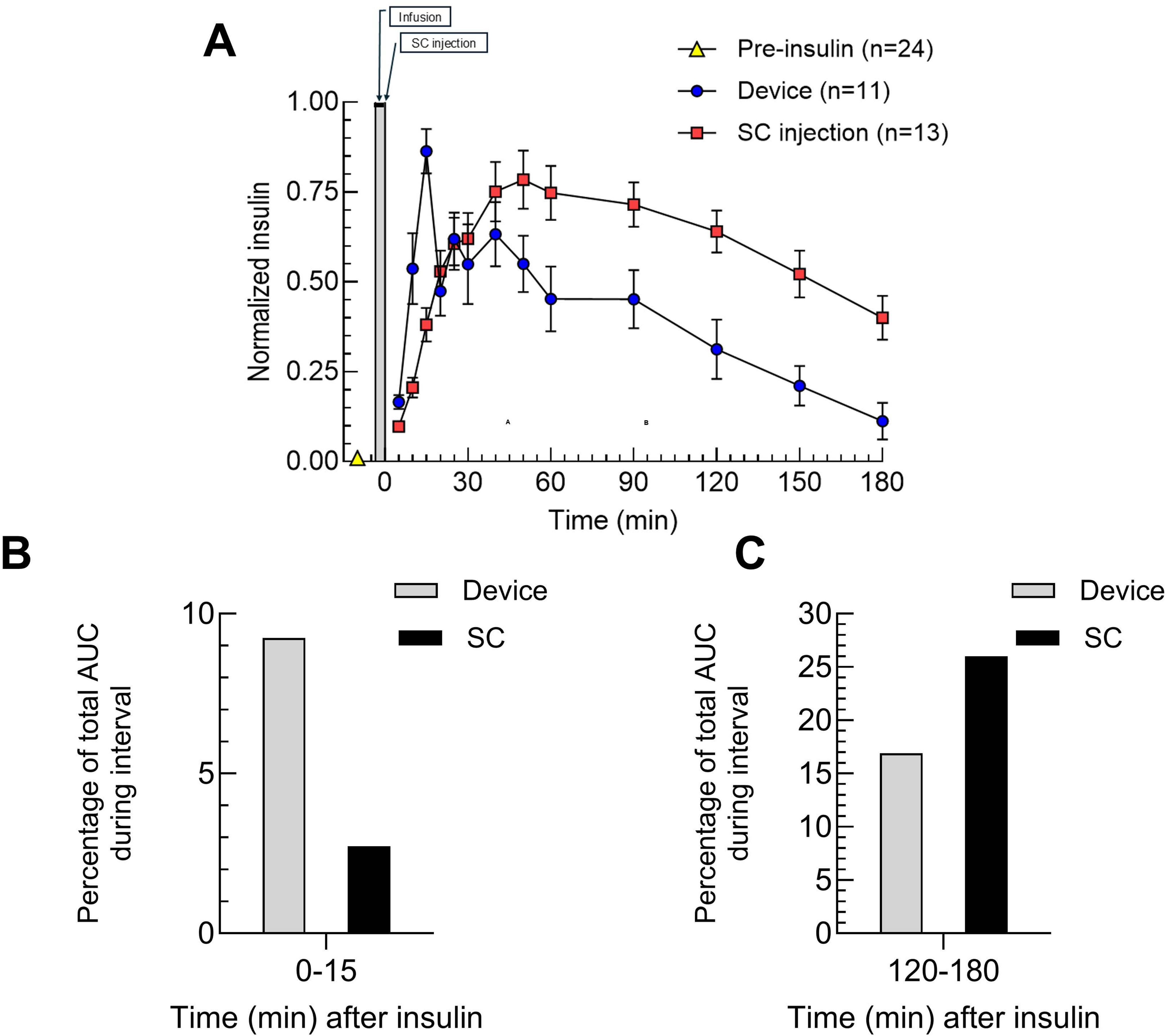
**A**. In sheep, human regular insulin (Humulin R – 10 units as a bolus) is significantly more rapidly absorbed when delivered by subcutaneously implanted 0.5 cm^2^ microchambers than when administered by conventional SC injection. The data during the 15 min interval *before* delivery of insulin indicate that the contribution of endogenous insulin to the total concentration is inconsequential. With microchambers, insulin was delivered over ∼3.5 min (vertical gray bar); t = 0 was set by the *conclusion* of insulin delivery. With SC injection via syringe, withdrawal of the needle marked time zero. The *peak* values are evident from the curves: for SC injection, 50 min, and for microchamber delivery, 15 min. **B**. The area under the curve (AUC) for the earliest (0 – 15 min) interval illustrates the very rapid absorption of insulin when insulin is delivered by device. In contrast, a later 120-180 min interval portrayed in **C** reveals the slower absorption following SC injection compared to device delivery.

The significance of the observation was confirmed by determining the area under the curve, AUC, for the two curves depicted in **Figure 3A**. Over the first 15 min after insulin administration, the *fraction of total AUC* delivered by microchamber was significantly greater than the fraction of AUC for SC injection (**Figure 3B**). During a later 60 min (120-180 min) interval, a significant difference was again documented, but in the opposite direction; the SC injection peak was significantly greater than with microchamber delivery (**Figure 3B**). These data indicate that insulin administered by microchamber reaches the circulation substantially more rapidly than by SC injection^33–37^. More rapid absorption leads to a shorter time to reach peak concentration (T_max_) and a shorter duration of action. The smaller total AUC for device delivery of insulin in sheep compared to SC injection might also be due in part to the subcutaneous tissue response to the implanted device.

### Delivery of regular insulin via subcutaneously implanted vascularized microchambers in minipigs accelerates insulin absorption and improves the metabolic clearance rate of glucose

An unavoidable constraint of the sheep model is that blood glucose concentrations fluctuate independently of exogenous insulin delivery. The STZ-diabetic minipig is, in contrast, an ideal large animal model with which to assess both insulin kinetics and the metabolic clearance of glucose. In IAGTs conducted 28–49 days after microchamber implantation, the time to peak insulin concentration after administration of 5 units Humulin R to minipigs by conventional SC injection was 180 min whereas the same dose of Humulin R delivered via Procyon 0.5 cm^2^ footprint microchambers was 15 min, a 92% reduction in time to peak concentration (**Figure 4A**); the two curves were significantly different by two way ANOVA (p<0.001). However, the peak insulin concentrations (SC, 670 pM and device, 720 pM) and the total amounts of insulin appearing in the circulation, represented by the AUC_0-360_ min (SC, 400.8 and device, 307.5 pmol*min/L), were not statistically significantly different between the two routes of delivery.

**Figure 4.**
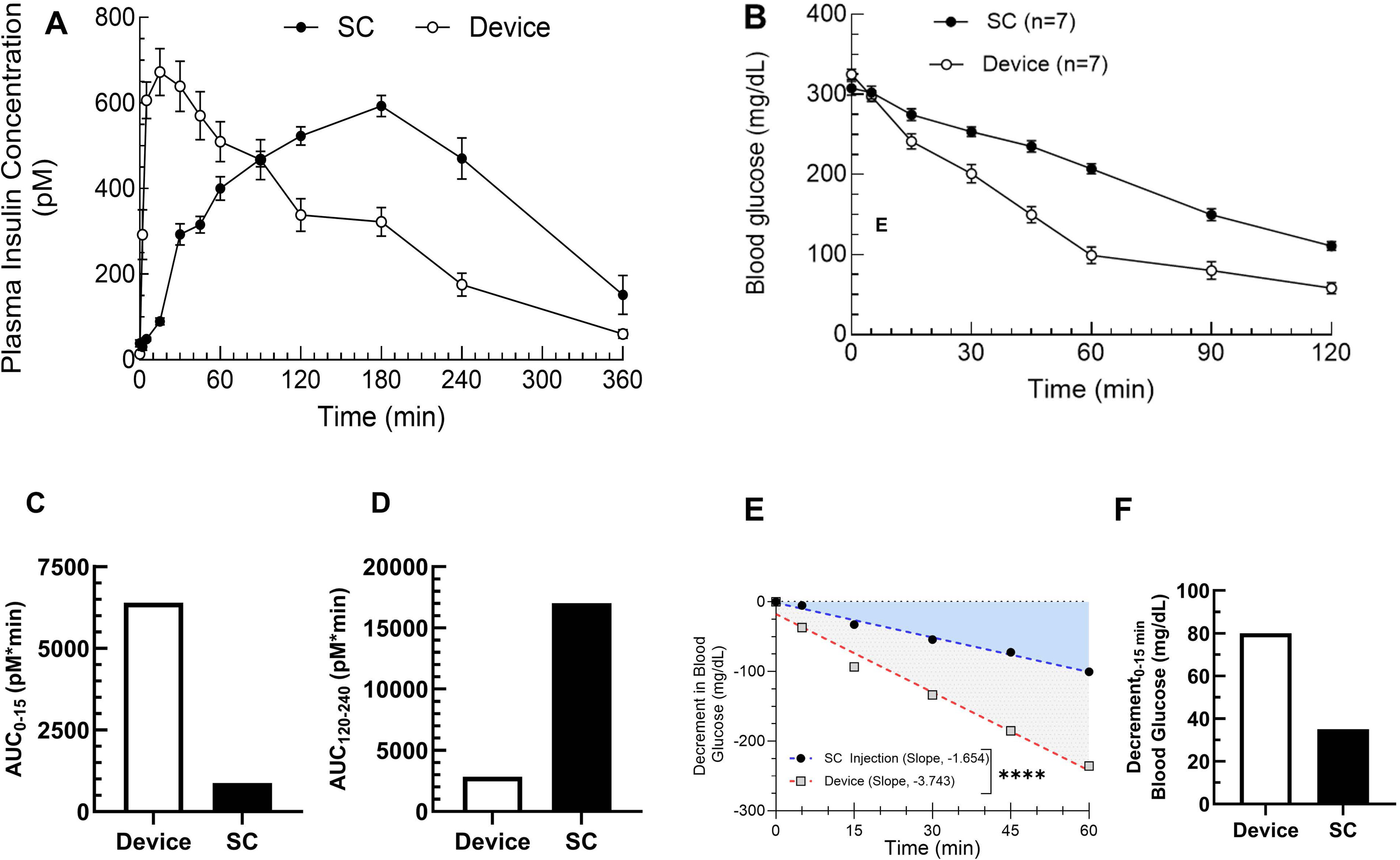
Insulin absorption and glucodynamic tests (IAGT) of microchamber delivery versus SC injection of a 5 unit bolus of regular human insulin (Humulin R) in the STZ-diabetic minipig. Shown in (**A)** are plasma insulin concentrations after delivery of insulin by conventional SC injection (n=7) and by 0.5 cm^2^ microchamber (n=7), 28-49 day after implantation. The contemporaneous effects on blood glucose concentration are depicted in **B.** The areas under the curve (AUC) for device and SC delivery of Humulin R insulin over the first 15 minutes (**C)** following administration show that the AUC for device delivery is 9.14X that for SC injection. **D.** At later time points the AUC for device delivery is much lower as a consequence of more rapid absorption and thus elimination of the administered insulin. **E**. The metabolic clearance rates^56^ of blood glucose over the first hour after administration of insulin via device versus SC injection was significantly more rapid. Similarly, the absolute decrement in blood glucose (**F**) between 0 and 15 minutes of the curves shown in **B** was significantly greater after delivery by device.

The time to reach peak insulin concentration in the blood (T_max_) is a clinically pivotal parameter in the context of diabetic patients’ efforts to control postprandial hyperglycemic excursions. A delivery method that provides more rapid insulin absorption will lower the blood glucose concentration faster, thereby allowing the patient to quickly regain blood glucose levels in their target range. A comparison of the AUC for the first 15 minutes after injection by device or SC injection of Humulin R (**Figure 4B**) revealed that the AUC, representing the recipient’s exposure to insulin, is 9.1X greater for device delivery compared to standard SC injection. More rapid absorption allows for more rapid elimination, reducing the amount of insulin onboard at later times and lessening the risk of hypoglycemia after a meal. Conversely, the later 2-hr AUC_120-240min_ revealed a substantial residual depot of insulin after SC injection (**Figure 4C**); the AUC is greater for SC injection compared to device delivery because more of the insulin from the device had already been eliminated.

Because the minipigs had been rendered diabetic with STZ before initiating the study, blood glucose data was simultaneously compiled following the insulin deliveries described above. The t=0 blood glucose concentrations of each animal confirmed hyperglycemia but the glucose values varied somewhat from one subject to the next. However, the mean blood glucose concentrations preinjection for the two groups were not statistically different so the glucose concentrations were not normalized. The fall in blood glucose after delivery by standard SC injection versus via a microchamber is shown in **Figure 4B**. A clinically important parameter, the metabolic clearance rate of glucose, was significantly (p<0.0001) greater after insulin delivery via microchamber than with conventional SC injection. There were significant differences between the two delivery methods in rate of glucose decrease; over the first 15 min, the slope of the glucose curve was -2.3 mg/dL/min after SC injection and by microchamber, -5.6 mg/dL/min, about 2.5 X faster. The slopes remained significantly different over the first hour (**Figure 4E)** as was the absolute decrement of blood glucose concentration in the first 15 min (**Figure 4F**).

Thus, as previously reported in the rat^18^ and documented above in sheep, regular insulin delivered via a maturely vascularized SC implanted microchamber as opposed to conventional SC injection in the diabetic minipig, enjoys significantly faster time-to-peak insulin absorption. Glucose kinetics, notably the metabolic clearance rate, were concomitantly significantly improved both in earlier timing and greater extent, a clinically impactful improvement for the T1D patient.

### Microchambers explanted from sheep and minipigs exhibit rapid, extensive neovascularization without FBR

It is well-documented that achieving a mature vasculature surrounding microchambers implanted in the SC space is a gradual process, requiring weeks or longer depending, for example, upon membrane material and recipient species ^18,38–40^. H&E-stained sections of microchambers explanted from sheep 60 days after implantation (**Figure 5A,B)** revealed extensive neovascularization. Not coincidentally, in other sections stained with Masson’s trichrome, there was little if any fibrosis.

**Figure 5:**
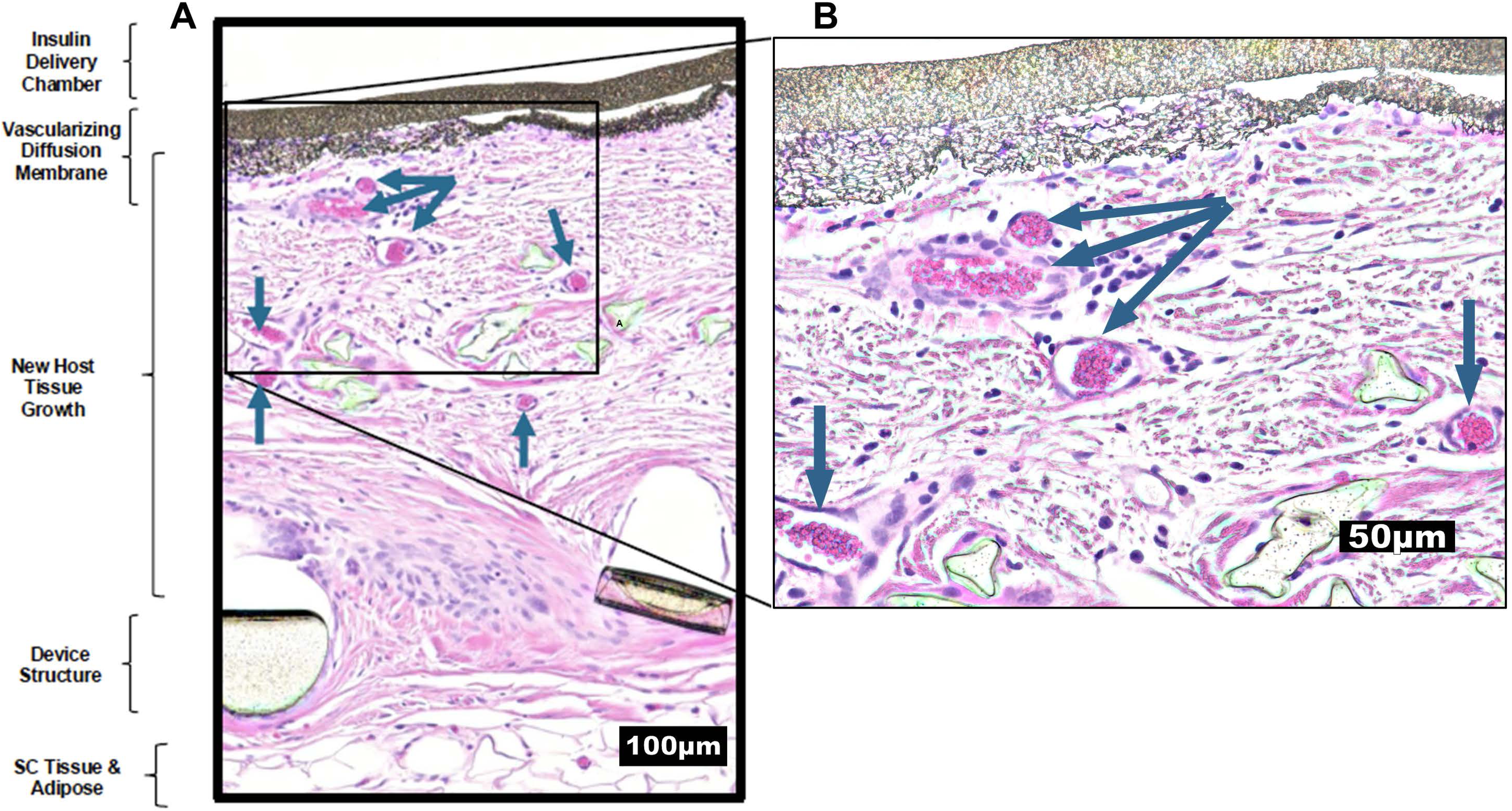
Robust neovascularization of a 0.5 cm^2^ microchamber implanted subcutaneously in a non-diabetic sheep; it was explanted after 60 days’ residence. **(A)** H&E stained section at 100X total magnification. As labeled in the left margin, a portion of the *insulin delivery chamber* and one of its *diffusion membranes* is seen in the upper portion of the image and surrounding *SC tissue and adipose cells* in the lower portion. (**B**) At 400X magnification, vessels (arrows) containing red blood cells are readily apparent in close approximation to the diffusion membrane. Black scale bars are included in each image.

Histologic inspection of microchambers and the surrounding SC tissues removed 57 - 66 days after implantation in minipigs was likewise notable for the absence of a foreign body response (FBR), evidence for which would include multi-nucleated giant cells and collagen deposition. Instead, progressive vascularization is visible in H&E sections (**Figure 6A**) and CD31-stained images (**Figures 6B,C**), and by Masson’s trichrome stain (**Figures 7A-C**). Trichrome staining shows loose regions of collagen adjacent to the circular structures (cross sections of polyester fibers that make up an exoskeleton of the microchamber) but not within 200-300 microns of the vascularizing membrane; this region instead contained vascular structures. **Figure 7A-C**, constituting a virtual representative ‘time course’ of tissue responses outside microchambers after 4, 6 and 8 weeks, illustrates persistent vascular structures. Such neovascularization around devices possessing similar vascularizing membranes have been reported to persist for up to 12 months of follow-up ^19,21,40–47^.

**Figure 6.**
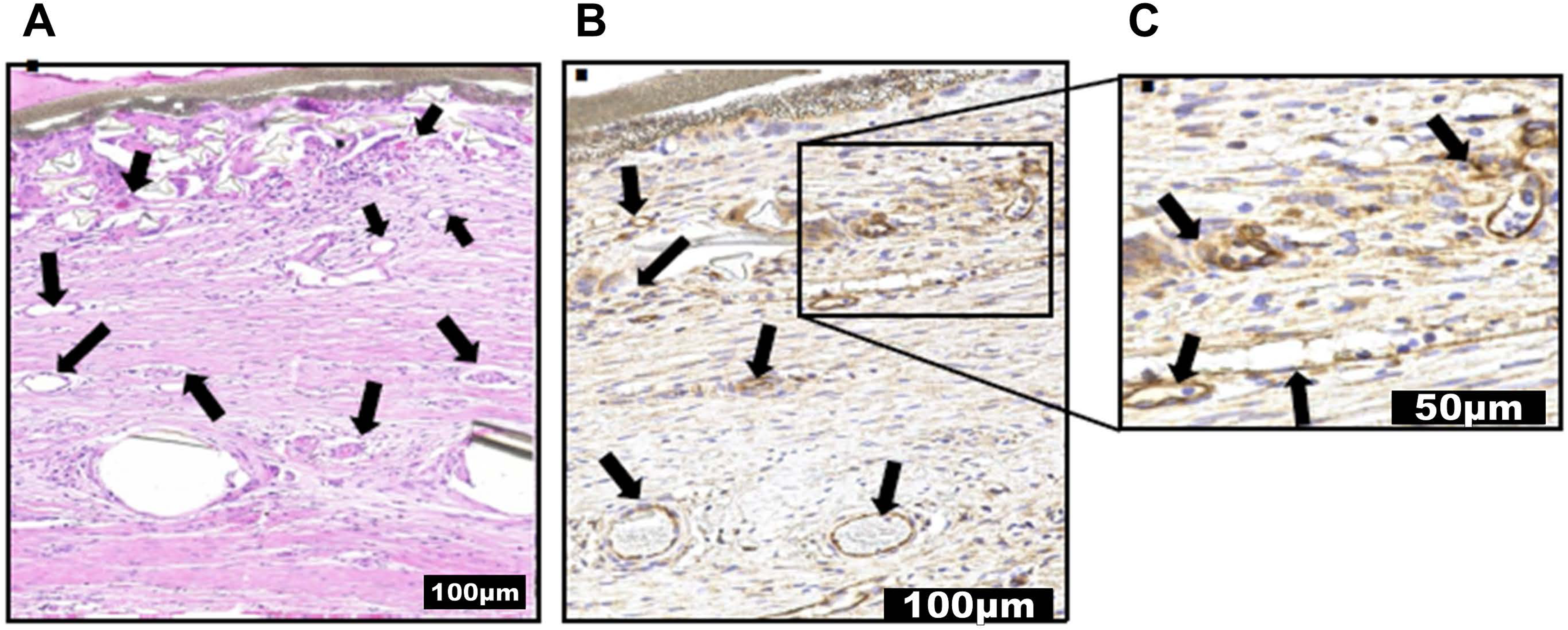
Robust neovascularization and no visible FBR surrounding microchambers explanted after 57 days residence in the subcutaneous tissue of a diabetic minipig. The microchamber shown had not been used for insulin delivery. (**A**) H&E staining with DAB highlights vascular endothelial cells (arrows). Larger vessels are visible outside the microchamber structure. (**B,C**). CD31 staining of endothelial cells that line vascular structures and lymphatics. **(C)** The higher magnification image reveals smaller vessels (arrows) within 50µm of the diffusion membrane. The 50 and 100 µm black scale bars are labeled accordingly

**Figure 7.**
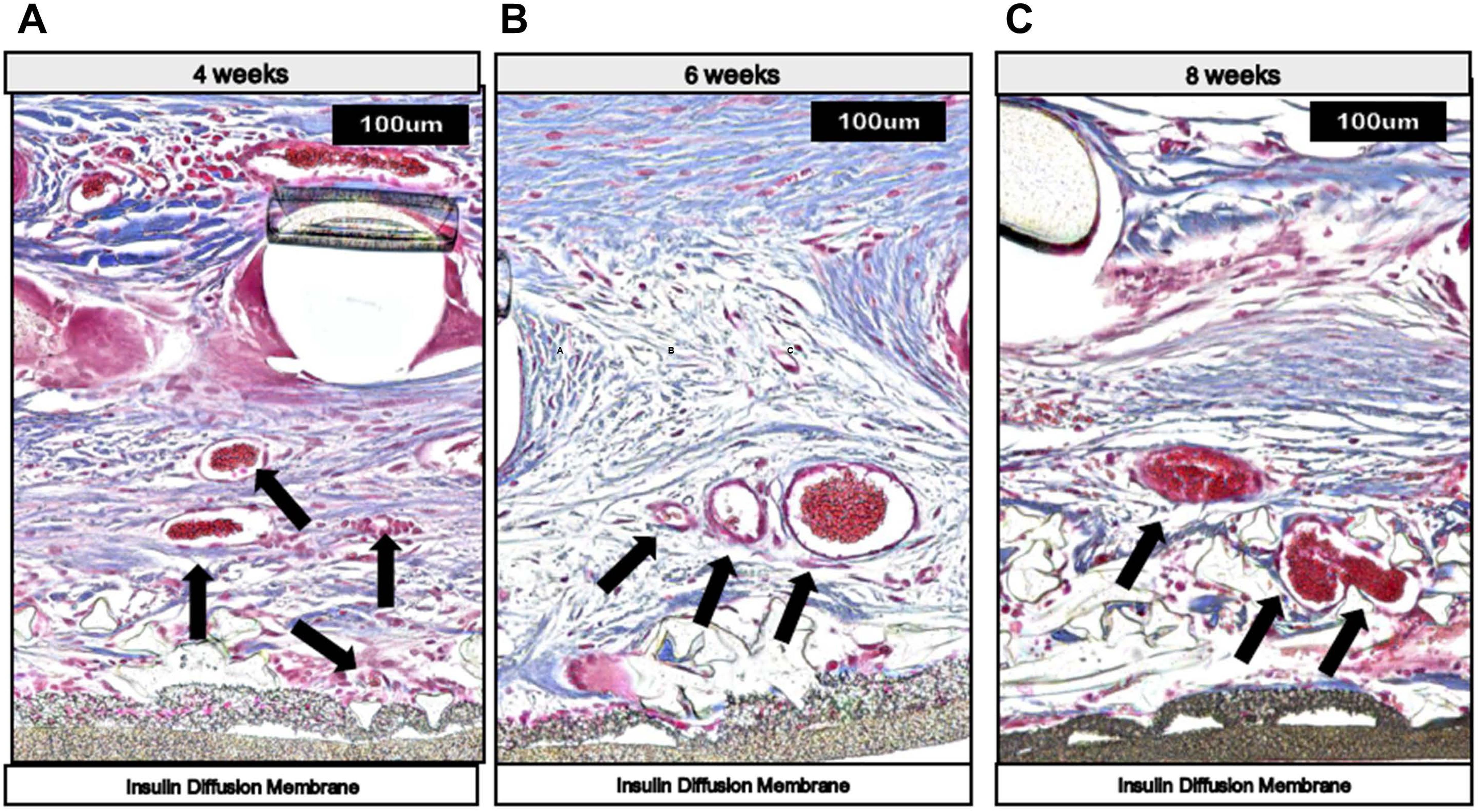
A ‘time course’ showing the SC tissue microenvironment surrounding identical insulin delivery microchambers explanted from three separate nondiabetic sheep after (**A)** 4 weeks, (**B)** 6 weeks and (**C)** 8 weeks of implantation. Neovascularization is evident at each time point and the lack of fibrosis is emphasized by the Masson’s trichrome stain which stains connective tissue pink; muscle, red; and collagen fibers, blue. Nuclei were stained with Weigert’s Iron Hematoxylin. Several larger vascular structures, containing RBCs, are seen in close proximity to the diffusion membrane (black arrows). The scale bar in each image is 100 µm.

The histologic evidence, in **Figures 5,6** and **7**, of early functional neovascularization, and the paucity of fibrosis or other evidence of foreign body response surrounding the implants, suggests the likelihood of long-term functionality unimpeded by host responses to the microchambers, a critical clinical consideration.

## DISCUSSION AND CONCLUSION

The principal objective of the investigations reported herein was to demonstrate that, in two larger preclinical animal models, delivering *regular human insulin* (Humulin R) via a small SC-implanted, PTFE microchamber achieved peak absorption much sooner than by SC injection. The time to peak insulin concentration was also shorter than that reported for even the fastest ultra-rapid insulin formulations given by conventional SC injection; the latter have reported times to peak at 30 – 90 min in humans whereas delivery of regular insulin by microchamber achieved a mean peak time at 15 min in both minipigs and sheep. Notably, the metabolic clearance rate of glucose over the first 15 min was more than doubled in diabetic minipigs. This represents a demonstrable clinical advantage in reducing, if not eliminating, the pre-meal anticipatory gap that diabetic individuals otherwise must routinely plan. A second clinical implication is that very rapid absorption prevents the accumulation of excessive residual insulin after SC injection. Absorption of insulin delivered into the subcutis is complex and difficult to model^37,48,49^; thus, the availability of insulin from these occult depots of SC and plasma insulin is unpredictable. With exercise, for example, they may be more rapidly absorbed^50,51^, not infrequently with consequential hypoglycemia.

The data presented herein also argue that sheep and the well-studied minipig are suitable large animal models for the investigation of diabetes and its therapies. In addition to larger size (∼55 kg in adults), the docility of sheep renders them a particularly attractive model for complex procedures or extended studies evaluating external attachments, such as insulin pumps and continuous glucose meters (CGM).

We have already emphasized that the consequential reduction in time to peak concentration and the remarkable increase in metabolic clearance rate of glucose are of predominant clinical importance in periprandial and exercise-related glucose control. No less importantly, the development of closed-loop or “artificial pancreas” systems which leverage increasing sensitivity and responsivity of glucose sensors, the remarkable sophistication of today’s dosing algorithms, and the ever-increasing precision of insulin pumps ^52–55^ still face a stubborn hurdle: the inconstant, unpredictable interval between delivery of insulin into the SC space and its peak concentration in the blood stream ^52^. Achieving substantially more rapid, consistent insulin absorption, while obviating the many adverse consequences of repeated SC injections or pump cannula placements, would represent an important clinical advance for insulin-dependent diabetic patients. We suggest that a small, SC implantable, vascularizing, durable and well-tolerated microchamber would overcome the major remaining impediment to highly responsive, accurate glucose regulation, ‘closing the loop’ of the last remaining major obstacle to the artificial pancreas. To that end, the design of our microchambers is constantly evolving to reduce their form factor and to facilitate their easy, secure and safe connection with today’s precision insulin pumps via existing tubing sets but without the need for cannulae.

## Data availability

All relevant data are included in the manuscript.

## Acknowledgements

Portions of the minipig data presented herein were published in abstract form in the Proceedings of the Advanced Technologies and Treatments for Diabetes Conference (ATTD 2025), Amsterdam, Netherlands, March 19-22, 2025:

Amy Kelly, Trisha Fabijanic, Leah Steyn, Charles Putnam, Delaney Drew, Demetri Vlahos, Stephanie Rinaldi, Scott Ajax, Thomas Loudovaris, Robert Johnson, and Klearchos Papas. RAPID INSULIN KINETICS FOLLOWING BOLUS INTO VASCULARIZED MICROCHAMBERS IMPLANTED SUBCUTANEOUSLY IN DIABETIC PIGS. *DIABETES TECHNOLOGY & THERAPEUTICS* Volume 27, Supplement 2, 2025 Mary Ann Liebert, Inc. DOI: 10.1089/dia.2024.78502.abstracts (EPV299/#999).

## Author Contributions

A.C.K.: Conceptualization, methodology, investigation, data curation, and writing-original draft preparation. L.V.S.: Conceptualization, methodology, investigation, data curation, and writing-original draft preparation. T.M.F.: Methodology, investigation, data curation, and methodology, and writing-original draft preparation. R.J.: Conceptualization, methodology, formal analysis, supervision, and writing-revision and editing. D.A.D.: Investigation and writing-original draft preparation. D.A.V.: Investigation and writing-original draft preparation. S.R.: Investigation and writing-original draft preparation. S.A.: Investigation and writing-original draft preparation. S.A.: Investigation and writing-original draft preparation. E.H.S: Methodology, data validation. T.L.: Conceptualization, formal analysis, investigation, supervision, visualization, and writing-revision and editing. S.W.L.: Conceptualization, methodology, investigation. C.-H.H.: Data and statistical validation. C.W.P.: Formal analysis, methodology, validation, visualization, and writing-revision and editing. KKP.: Conceptualization, formal analysis, funding acquisition, methodology, project administration, supervision, and writing-revision and editing.

## Statements and Declarations

### Ethics and approval statements

The University of Arizona Institutional Animal Care and Use Committee approved the experimental procedures used in this study, Approval Number 15-565, February 6, 2021, for minipigs, and IACUC Protocol #2022-0873, approved May 29, 2025, at the University of Arizona Agricultural Research Center, for sheep.

